# A glycomutant library reveals site-specific contributions of N-glycans across the Teneurin-3 extracellular domain

**DOI:** 10.64898/2026.11.27.769705

**Authors:** Agathe Henocq, Cátia P. Frias, Martin Pabst, Thieme Schmidt, Dimphna H. Meijer

## Abstract

N-glycosylation is a key post-translational modification that regulates folding, stability, and surface chemistry of nearly all cell-surface and secreted proteins in diverse cellular contexts. Yet how it acts at individual sites on large multidomain adhesion molecules remains poorly defined. Teneurins are synaptic cell-adhesion molecules whose extensively glycosylated extracellular domain (ECD) mediates trans-synaptic recognition. However, the functional contribution of these glycans is unknown, and no site-resolved tools have been available to test it. Here we establish such resource for the mouse Teneurin-3 ECD, namely a site-specific glycoproteomic map with a complete single-site glycomutant library in which every N-glycosylation sequon is individually disabled. We use this resource to assess N-glycan modification at three stages: glycan maturation, expression and secretion, and protein stability. First, we employ LC-MS/MS analysis to show that the Teneurin-3 extracellular domain is decorated with heterogeneous N-glycans at 16 sites in mammalian HEK cells and reveal site-specific heterogeneity. Second, using the glycomutant library, we find that efficient expression and secretion of the ECD depends on several YD-shell sites and one ABD site, which together include all three sites carrying only immature glycans. Third, among the well-expressed and secreted mutants, protein stability was largely preserved, except for one TTR-domain site (N892). These data together provide a domain-specific view of how N-glycosylation influence the maturation, secretion and stability of Teneurin-3 ECD, and deliver a glycoproteomic resource as starting point for elucidating how N-glycosylation contributes to the surface chemistry of cell adhesion molecules at the neuronal synapse.

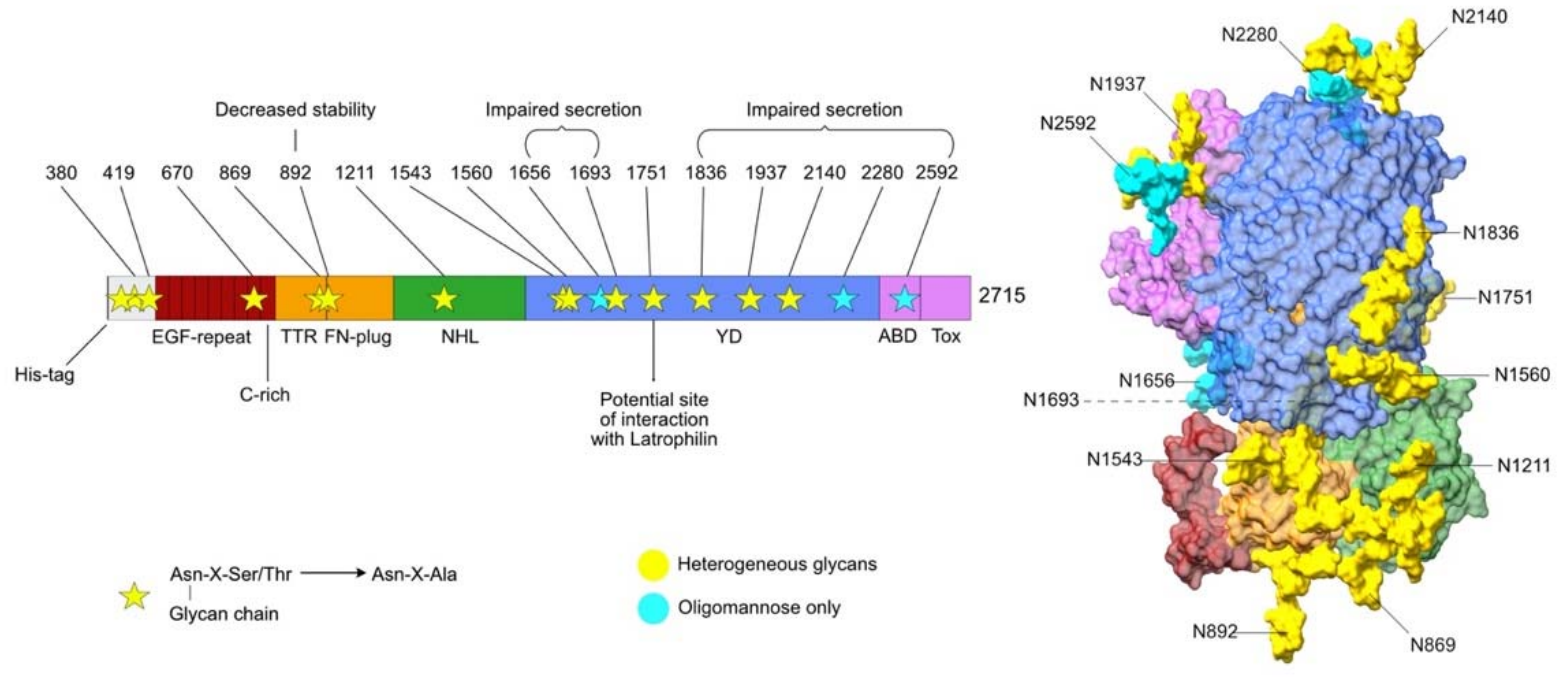

## Introduction

Glycosylation is one of the most abundant post-translational modifications, altering nearly all secreted and membrane proteins in eukaryotes^1^. Among its various forms, N-glycosylation is a protein modification consisting of the addition of a glycan chain to asparagine residue within a specific consensus sequence, namely Asn-X-Ser/Thr, where X can be any amino acid except a proline^2^. N-glycosylation first occurs co-translationally in the endoplasmic reticulum (ER), where it regulates proper protein folding and quality control. It was shown that coordination between protein translation and N-glycosylation contributes to protein folding both directly, by stabilizing intermediate secondary structures, and indirectly, by recruiting chaperone proteins to the site of synthesis^3–6^. The importance of these processes is further highlighted by multiple studies showing retention of misfolded proteins in the endoplasmic reticulum (ER) due to defective N-glycosylation^7–10^. However, not all glycosylation sites are essential for achieving a properly folded conformation^11^, as the role of N-glycosylation extends beyond supporting protein folding. Beyond the ER, N-glycosylation continues as the correctly folded protein transitions to the Golgi apparatus, where glycans are trimmed and extended, thereby profoundly modifying the surface properties of mature proteins^6^. When proteins transit from the ER to the Golgi, their N-glycan chains typically are oligomannose chains, composed of two N-acetylglucosamine residues linked to a branched structure of up to eight mannose residues. In the Golgi, these glycans may remain in their oligomannose state, or be converted into hybrid or complex structures by the addition of other sugar moieties on one or more branches. The structural diversity generated by these sequential modifications, enabled by the highly compartmentalized architecture of the Golgi, makes glycosylation a powerful mechanism for expanding protein diversity beyond their amino-acid sequence^12,13^.

The effects of adding a glycan chain on protein folding and stability remain incompletely understood^6^. Interestingly, only about two-thirds of all consensus sequences are actually glycosylated^14^. These sites often occur in hydrophobic regions of the protein, where glycans are thought to mask the exposed hydrophobic surfaces, thereby improving solubility and stabilizing folding intermediates. In addition, it has been shown that glycosylation sites are frequently found between secondary structural elements, suggesting a potential role in the formation of these structures during protein folding^6^. Simulations indicate that glycosylation can reinforce proteins’ thermostability by destabilizing the unfolded state, with the outcome depending on the number, position, and hydrophobicity of glycans as well as their attachment sites^15,16^. In naturally occurring proteins, glycosylation at certain sites is required for correct folding, whereas other sites have little or no impact on the folding process^11^. Consistently, introducing N-glycosylation sites experimentally yields highly variable effects depending on the local environment^5^. This indicates that the role of glycosylation is highly site-specific and cannot be generalized across all potential glycosylation motifs. Taken together, these findings emphasize that the structural impact of N-glycosylation is largely context-dependent. To fully understand its role in a particular protein of interest, each glycosylation site must be studied individually.

At the cell surface, N-glycans directly influence protein–protein interactions by sterically masking or exposing binding surfaces and by altering local charge and hydrophobicity, thereby acting as modulators of molecular recognition. Such recognition is especially critical at the neuronal synapse, where selective adhesion between pre- and postsynaptic membranes drives synapse formation. This is a process in which N-glycosylated proteins are both highly enriched and functionally important^14−20^. Adhesion at the synapse is directly mediated by synaptic cell adhesion molecules (CAMs), which form *trans*-interactions across the synaptic cleft and, in several cases, are already known to rely on N-glycosylation to tune these interactions. For instance, Fogel et al. showed that three N-glycosylation sites, located within or near a SynCAM-1 and SynCAM-2 binding interface, presented opposing effects on their interaction and ability to induce synapse formation^17^. Another study demonstrated that Neuroligins, a well-characterized class of neuronal CAMs, exhibits extensive glycan heterogeneity in a brain region- and isoform-dependent manner^18^. While N-glycosylation was not required for Neuroligin expression or stability, its absence caused ER retention of the protein. Similarly, the neural cell adhesion molecule (NCAM) has been extensively studied for its polysialylation motifs, which are essential for synaptic plasticity during brain development^19–22^. Finally, in C. elegans, Rahman et al. elegantly demonstrated the functional complexity of N-glycosylation in synapse formation: the presence of specific N-glycan structures at defined sites, regulated by a conserved mannosidase, was found to be crucial for the Menorin adhesion complex to orchestrate dendrite patterning^23^. Despite these advances, the contribution of glycosylation to most neuronal CAMs remains unexplored. One such example is the Teneurin family, a group of type II transmembrane proteins that mediate cell-cell adhesion at neuronal synapses.

Here, we focus on Teneurin-3, implicated in synapse formation in both the hippocampus and the visual system^24–26^. Like other family members, it is a multi-domain protein, with many surfaces available for potential protein-protein interactions, either in homophilic or heterophilic fashion. However, whether and how its extensive glycosylation is deployed across these domains has not been examined. To address this, we mapped and functionally dissected N-glycosylation across the Teneurin-3 ECD. Using LC-MS/MS analysis, we show that all 16 of 18 sequons are glycosylated when Teneurin-3 is produced in mammalian HEK293E cells, showing substantial site-to-site heterogeneity. We then built a glycomutant library and used it to measure how each site contributes to expression, secretion and thermostability. Since glycosylation is cell-type specific, and particularly regulated in neurons^27^, these HEK293E data do not capture the native neuronal glycome. Rather, they provide a site-resolved framework and reusable resource to decipher the molecular logic by which site-specific N-glycosylation shapes the biochemistry of Teneurin-3, and by extension, offer mechanistic insight into how glycan-mediated modulation of adhesion molecules contributes to cell-cell recognition and adhesion in the central nervous system.

## Results

### Characterization of Teneurin-3 extracellular domain glycosylation profile

To characterize the N-glycosylation profile of the Teneurin-3 extracellular domain (ECD), Teneurin-3 ECD was expressed and purified from HEK293E cells, using affinity chromatography followed by size-exclusion chromatography. Purified Teneurin-3 ECD was digested separately with trypsin, chymotrypsin, and α-lytic protease and the three digests were analyzed individually by LC-MS/MS. Glycopeptide spectra were searched against the Teneurin-3 sequence using Byonic and manually curated to ensure confident site assignment. Merging the three datasets, which provided near-complete coverage of the ECD (96%), identified N-glycosylation at 16 sites across the extracellular domain. Two additional predicted N-glycosylation sites (N345 and N2051) showed evidence of glycosylation; however, the corresponding glycopeptide identifications did not meet the quality criteria applied in our analysis (PEP 2D ≤ 0.01 and Byonic score ≥ 200). These sites were therefore not included in the subsequent characterization of site-specific glycan composition. The remaining sites revealed substantial heterogeneity, with most sites carrying a mixture of oligomannose, hybrid, and complex glycans, whereas N1656, N2280, and N2592 were exclusively decorated with oligomannose glycans (Fig. 1). Several glycopeptide-spectrum matches were assigned glycan compositions containing only a single HexNAc residue, presumed to be GlcNAc. Because the conserved core of an N-glycan contains at least two GlcNAc and three Mannose residues, these assignments may represent incorrect or incomplete glycan composition assignments. This is particularly relevant for N670, for which all assigned glycan compositions contained only one HexNAc. Nevertheless, as the glycopeptides corresponding to N670 passed the threshold we selected and the peptide contained an N-glycosylation sequon, we retained this site for further analysis without assigning a definitive glycan composition. Further investigation will be required to characterize the glycosylation at this site.

**Figure 1:**
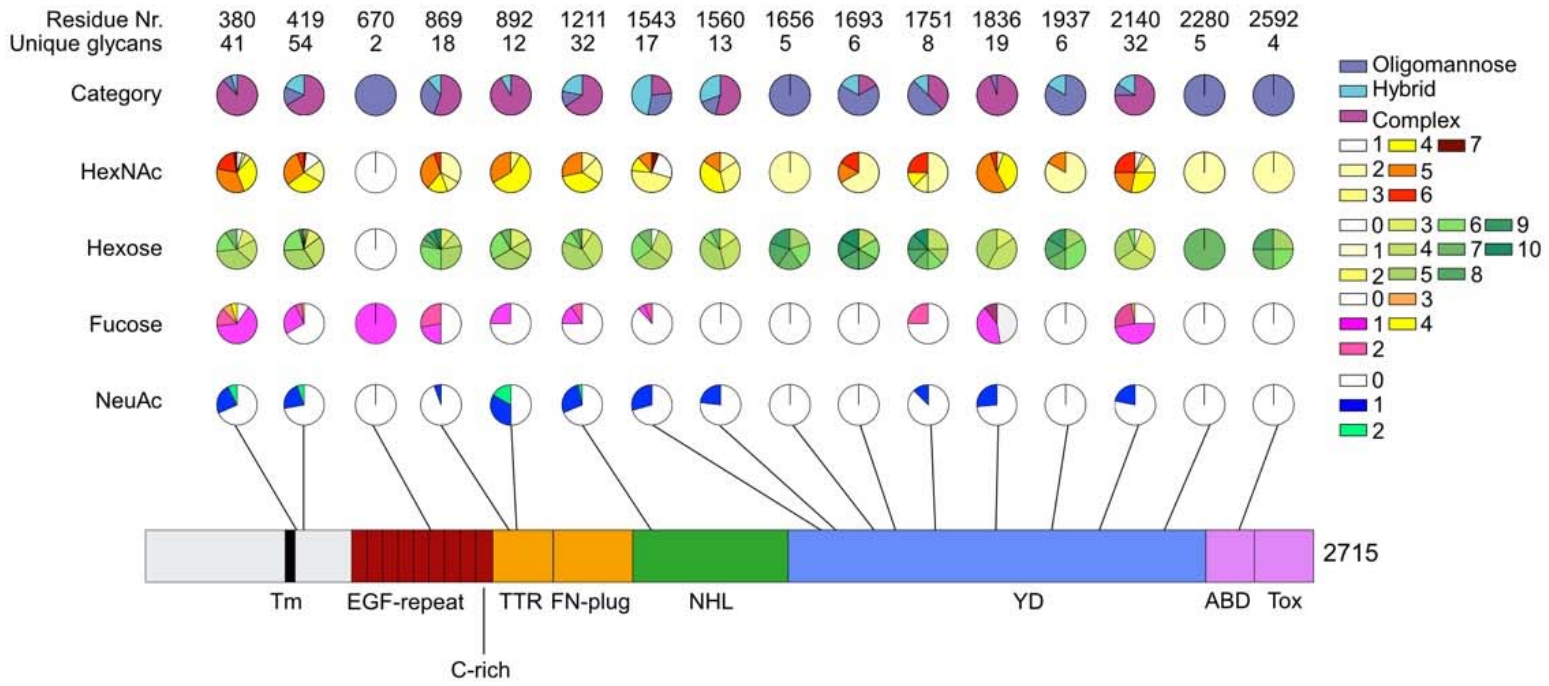
Glycosylation of the Teneurin-3 extracellular domain in HEK293 cells. The full-length Teneurin, illustrated in the lower part of the figure, consists of several domains organized from the N-terminal to the C-terminal end: transmembrane domain (Tm); eight epidermal growth factor repeats (EGF repeats); cysteine-rich domain (C-rich); transthyretin-like domain (TTR); fibronectin domain (FN); NHL repeat domain (named after ncl-1, HT2A, and lin-41); tyrosine-aspartic acid repeat domain (YD); antibiotic-binding domain (ABD); and Tox-GHH domain (Tox). The N-glycosylation sites along the length of the Teneurin-3 extracellular domain are labeled by amino acid position above the schematic. Below each site, the number of unique glycans detected is indicated. The relative abundance of different N-glycan chain categories (oligomannose, hybrid, complex) is shown in pie charts. This relative distribution is inferred from the number of the following sugar moieties, also represented by pie charts: N-acetylhexosamines (HexNAc), such as N-acetylglucosamine, hexoses like mannose, fucose, N-acetylneuraminic acid or sialic acid (NeuAc).

Moreover, most sites carrying hybrid or complex glycans contained both fucose and sialic acid. The exceptions were N1693, where neither residue was detected, and N1560, where only fucose was identified. Sialic acid carries a negative charge under physiological conditions and can therefore substantially influence the local electrostatic and surface properties of a protein. Although obtained in HEK293E cells and therefore not necessarily reflective of the neuronal glycome, these site-specific profiles, in particular the localized deposition of negatively charged sialic acid, suggest that N-glycosylation is positioned to tune the surface chemistry of the Teneurin-3 ECD in a site-resolved manner.

### N-glycosylation in YD-shell and ABD domain regulates Teneurin-3 expression and secretion

The characterization of glycan composition at each individual site of Teneurin-3 is useful for mapping glycosylation patterns; however, it is not sufficient to determine how individual glycan chains influence protein structure or function. Enzymatic deglycosylation or expression in glycosylation-deficient cell lines can offer global insights, but such approaches do not resolve the site-specific contributions of individual glycans and may confound downstream functional assays. To overcome this, we constructed a site-resolved glycomutant library of the Teneurin-3 ECD, in which each of the 16 N-glycosylation consensus sequences (Asn-X-Ser/Thr) previously identified as glycosylated was individually disrupted (Fig. 2A). To minimize potential artifacts caused by mutating the asparagine residue itself, which might affect local backbone conformation or domain folding, we substituted the serine or threonine residue in each motif by an alanine. Each resulting construct was fused to an N-terminal His-tag to facilitate detection and purification. The mutated sites span nearly the entire extracellular region of Teneurin-3, beginning near the membrane and moving outward, two sites lie proximal to the transmembrane region, followed by one each in the EGF domain, two in the TTR domain, another one in the NHL domain, nine within the large YD-shell domain, and one in the ABD domain; no sequons occurs in the cysteine-rich or Tox domains.

**Figure 2:**
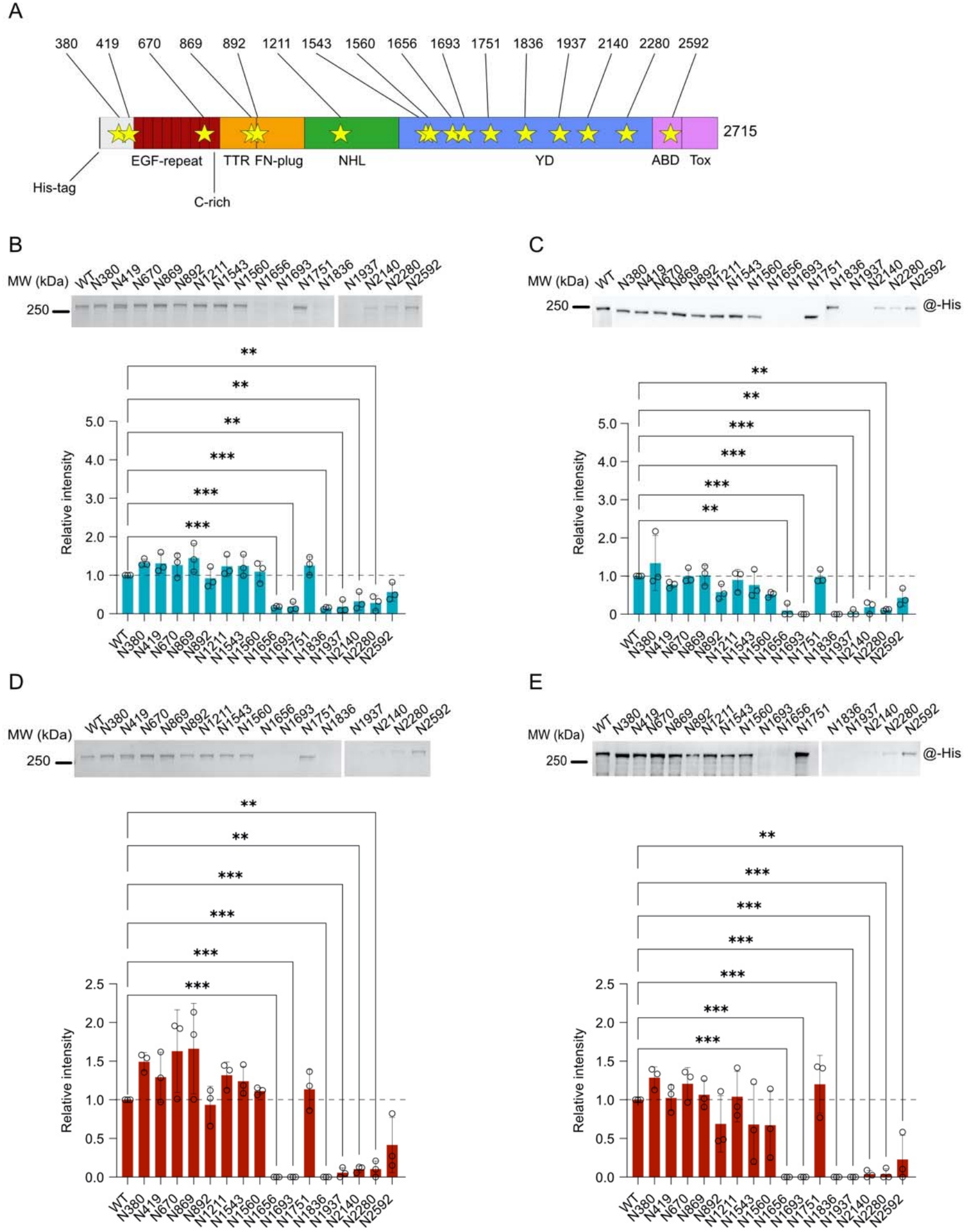
Expression and purification of the Ten3 ECD glycomutant library. A-Expression of the glycomutants analyzed by PAGE-Blue staining: samples of HEK293 cell medium transfected with each glycomutant plasmid from the library; B-Expression of the glycomutants analyzed by Western blot: the same cell media were probed with an anti-His antibody. C-Purification of the glycomutants analyzed by PAGE-Blue staining: after affinity purification, a sample of each protein solution was loaded on gel; D-Purification of the glycomutants analyzed by Western blot: the same protein solutions were probed with an anti-His antibody. Statistical significance between WT and each glycomutant was assessed using ANOVA; p-values < 0.05 are indicated by asterisks.

To gain insight on the role of individual glycosylation sites in protein expression and secretion, we performed cell-based expression analyses of all glycomutants from the library. Each construct encoded the Teneurin-3 ECD carrying a single site-specific glycosylation mutation, fused to a His-tag and equipped with a cystatin secretion signal peptide, and was transfected into HEK293E cells. The relative amounts of glycomutant proteins secreted into the culture medium were evaluated using SDS-PAGE followed by Coomassie Blue staining and Western blotting with an anti-His primary antibody. This quantification was performed across three independent replicates and normalized to the wild-type signal (Fig. 2B,C; Fig. S2; FigS. 3). Next, we performed small-scale affinity purification on the same cell culture supernatants using nickel-NTA beads to capture the His-tag fused to the Teneurin-3 extracellular domain, followed by identical Coomassie staining and Western blotting (Fig. 2D,E; Fig. S4; Fig. S5).

Across the glycomutant library, the YD-shell-specific mutants N1656, N1693, N1836, N1937, N2140, N2280, as well as the ABD-localized N2592, exhibited a significant reduction in recovery of secreted Teneurin-3 ECD relative to the wild-type, reflecting expression and/or secretion deficiencies of the protein. In contrast, the remaining glycomutants showed abundance levels comparable to those of the wild-type protein. Note that the results of the purification mirrored the input expression profiles, only slightly accentuating the observed differences. No discrepancies in band patterns or recovery efficiencies between input and purified samples were observed.

Taken together, these results indicate that secretion of the Teneurin-3 ECD depends predominantly on YD-shell N-glycosylation sites, along with one ABD site (N2592). The three sites bearing immature glycans (N1656, N2280, N2592) all fall within this set, suggesting a potential link between restricted glycan maturation and secretion efficiency.

### Thermal stability profiling identified a single TTR domain site that reduces Teneurin-3 ECD stability

To assess how site-specific N-glycosylation contributes to protein stability, we performed thermostability profiling on purified Teneurin-3 glycomutants. The SYPRO Orange-based thermal unfolding assay was first optimized to accommodate small-scale samples. We transfected HEK293 cells with each of the plasmids of the library and performed small-scale purifications using Ni-NTA beads. After on-bench imidazole elution, we used buffer exchange columns to remove imidazole. This protocol was performed in three independent experimental replicates, each measured in technical triplicate. For each biological replicate, wild-type and mutant proteins were expressed, purified, and analyzed in parallel to minimize variability between experimental batches, and each mutant was directly compared to wild type to detect shifts in melting temperature (Fig. 3). Note that for the glycomutants that displayed low abundance levels (N1656, N1693, N1836, N1937, N2140, N2280 and N2592), especially after purification (Fig.2D,E), thermostability data are shown in supplemental (Fig. S6).

**Figure 3:**
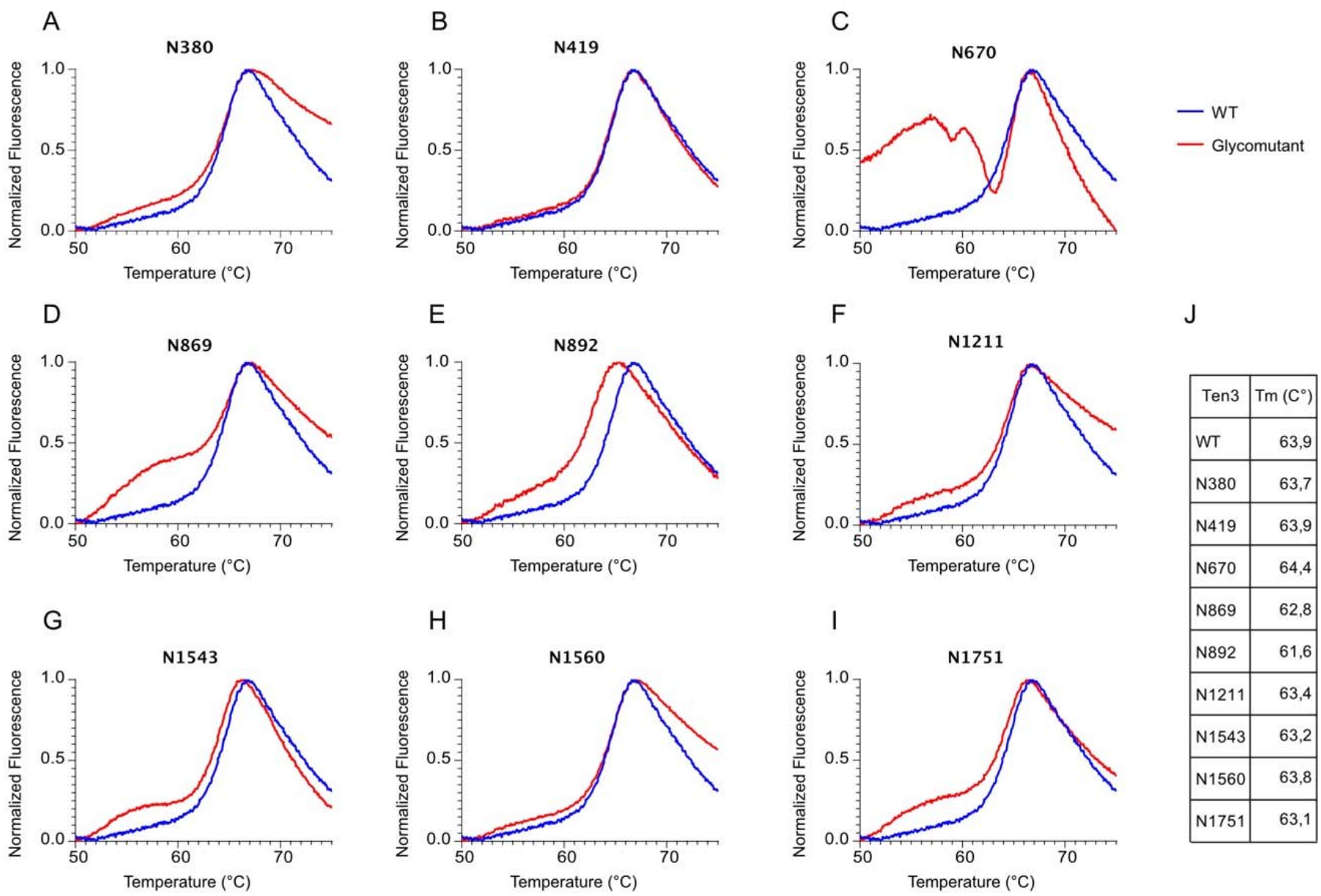
Thermostability assay of the Teneurin-3 ECD glycomutant library compared to the wild-type. Data within the 50–75°C range were normalized using the formula: (*x* − min(value))/(max(value) − min(value)), where *x* represents the fluorescence value at a given temperature point, and min(value) and max(value) correspond to the minimum and maximum fluorescence values observed across the dataset within the specified temperature range.

The results of these assays suggest that Teneurin-3 ECD has a melting temperature of approximately 65°C, a temperature at which half of the protein is unfolded. This agrees with the melting temperature of 65 °C previously reported for the Teneurin-3 ECD in a similar calcium-containing buffer^28^. The melting temperature remained unchanged for most mutants. Interestingly, the N892 mutant, located in the TTR domain, showed a clear shift in the melting curve, with a reduction of approximately 2°C in melting temperature compared to wild type, observed in all three biological replicates (FigS. 7). This mutant also exhibited a lower protein levels in the purified samples (Fig. 2D,E) compared to wild-type variants, although this difference was not significant.

Together, these results show that, among the well-expressed glycomutants, most N-glycosylation sites can be individually removed without substantially altering the thermal stability of the Teneurin-3 ECD, with N892 as an exception.

### Interdomain versus surface-exposed N-glycans in the Teneurin3-ECD ectodomain

To gain structural insight into the location of the glycans with respect to the overall protein structure of Teneurin-3, we first mapped a representative oligomannose or complex glycan, depending on the categories identified in Figure 1, onto the Teneurin-3 monomer structure (Fig. 4A). The first three identified glycosylation sites (N380, N419 and N670) are located in domains for which no experimental structure is available, and are not further considered here. Mapping the glycans on the structure showed that several glycans could form direct contacts between different domains, thereby possibly stabilizing the overall fold. Glycans are, however, notoriously heterogeneous and flexible. To account for this, we used GlycoSHIELD^29^ to graft all glycan conformers of a selected glycan (Man_9_GlcNAc_2_, referred to as Man9 in Fig. 4C, for oligomannose, and Gal_1_GlcNAc_2_Man_3_GlcNAc_2_Fuc_1_ referred to as FA2G1 in Fig. 4C for hybrid/complex) onto all 13 sites present in the structure (Fig. 4B). For site N2280, only ∼3 % of conformers could be placed without steric clashes, whereas all other sites tolerated more than 30% of the tested conformers (Fig. 4C).

**Figure 4:**
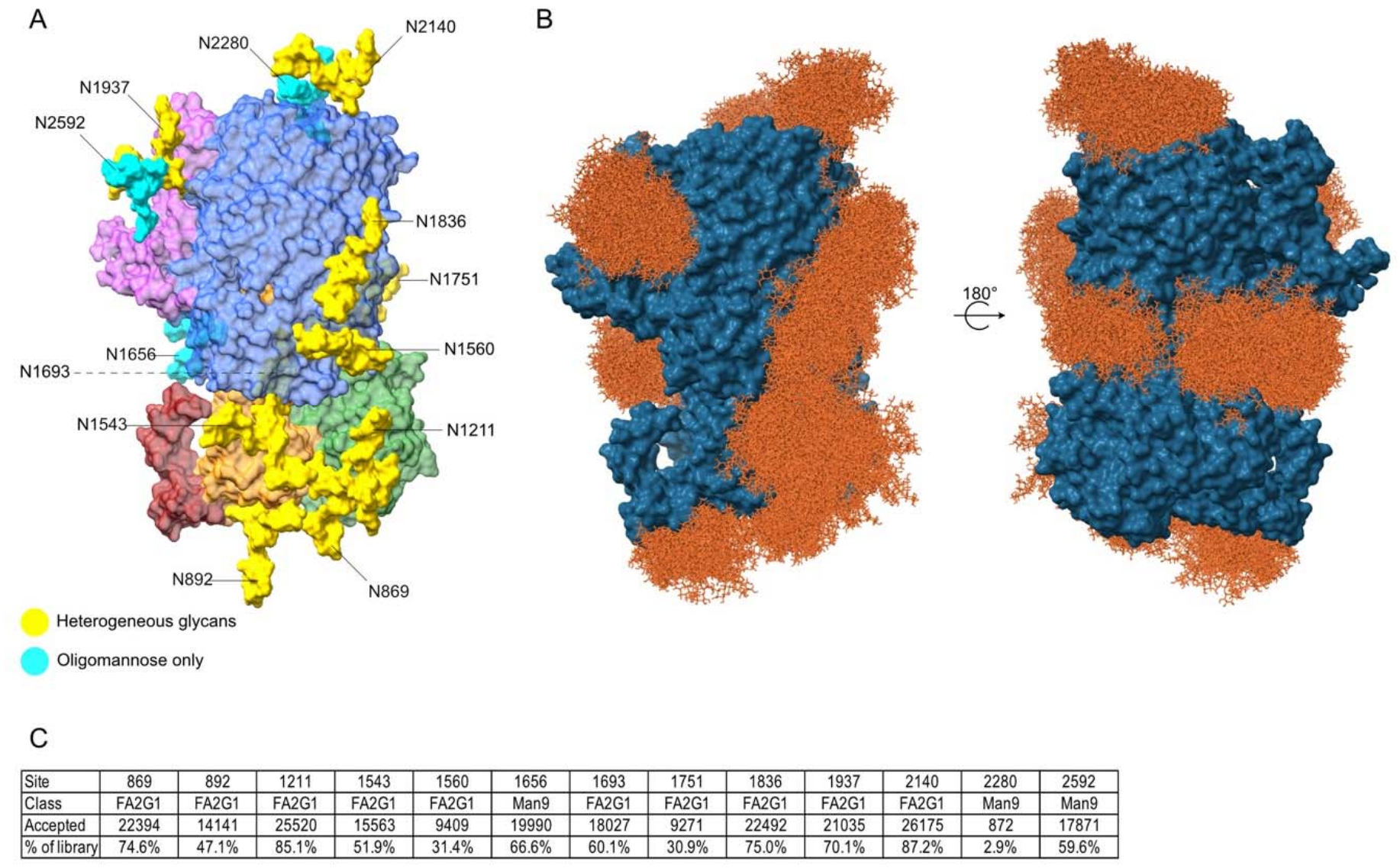
3D model of the Teneurin-3 extracellular domain decorated with N-glycans. The model represents the Teneurin-3 extracellular region from the last EGF repeat to the C-terminus and includes all modeled glycans from N869 onwards; N380, N419, and N670 are not represented. A. Teneurin-3 glycosylated model generated using ChimeraX 1.11.1 and GLYCAM (ref. Grant et al.). B. Teneurin-3 glycosylated model generated using ChimeraX 1.11.1 and GlycoSHIELD (ref.), shown in two views separated by a 180° rotation. C. For each Teneurin-3 N-glycosylation site modelled with GlycoSHIELD, the assigned glycan class (Man9 or FA2G1), number of sterically accepted glycan conformations, and fraction of the initial conformer library retained are shown.

The glycan shield reveals that several glycans may indeed stabilize inter-domain interactions. For instance, the glycan at N869 in the TTR domain is predicted to contact the NHL domain; N1543 in the YD shell is located closely to the C-rich domain; N1656 (oligomannose only) in the YD-shell reaches toward the EGF domain; N1937 (predominantly oligomannose) in the YD-shell contacts the ABD; and N2280 (oligomannose only) in the YD-shell engages the internal linker. In each of these cases, the glycan appears to connect two domains rather than decorate a single exposed surface.

A different arrangement is observed for the glycans at N892, N1211, N1560, N1836 and N2140, which align, together with N869 and N1543, along one face of the molecule. These sites are surface-exposed and do not contact any other domain; their glycans could shield or guide protein-protein interactions, or contribute directly to a binding interface. These sites also displayed a greater diversity of glycan compositions classified as hybrid or complex, consistent with the possibility that greater surface accessibility facilitates more extensive glycan processing. Glycans from both categories are essential for optimal expression/secretion, as represented in Figure 3.

N2592 (oligomannose) is of particular interest because it sits in the ABD at the position that, in the domain’s bacterial ancestors, forms the pocket occupied by a small-molecule, antibiotic-like ligand^30–32^. In Teneurin-3, this cavity instead might be filled or shielded by the N2592 glycan. This burial would explain the restricted oligomannose state of this site.

## Discussion

Our systematic glycomutant screen reveals a domain-specific tolerance to N-glycan removal within the Teneurin-3 extracellular domain. While several glycosylation sites could be mutated without affecting recovery or thermostability, seven mutants showed dramatically reduced abundance levels, and six of these were located within the YD shell. This suggests that glycans in the YD shell are more critical for efficient production and extracellular recovery of Teneurin-3 ECD. Whether this reflects defects in protein folding, intracellular quality control or secretion remains to be determined.

By integrating expression data with site-specific glycan profiles obtained from mass spectrometry, we directly compared the functional requirements of individual glycans with their biochemical processing in HEK293E cells. Notably, we found that the three sites carrying exclusively oligomannose type glycans (N1656, N2280, and N2592) were all essential for protein recovery, suggesting that these glycans might facilitate proper folding or maturation of Teneurin-3 ECD. Although these sites appear surface accessible in the monomeric structure (Fig. 4), their persistent oligomannose state suggests limited glycan maturation, potentially reflecting partial burial or steric shielding in the folded dimeric state of the protein that may reduce accessibility to Golgi resident processing enzymes^33^.

The structural context of the glycosylation sites provides further insight into their differential effects on folding and stability. A striking pattern, as mentioned above, is the clustering of expression-impairing glycosylation sites within the YD shell. The YD shell is a large and complex structural domain thought to require extensive intramolecular organization. This suggests that glycosylation is particularly important for stabilizing folding intermediates in this region, potentially facilitating domain assembly by preventing misfolding in a chaperone-like manner. However, not all glycans in the YD shell are equally critical: mutations at N1543, N1560, and N1751 did not impair expression or thermostability. The former two sites are located at the N-terminal edge of the shell and are distant from known binding interfaces. Further research will thus be required to establish their function. In contrast, N1751 is located at the binding interface between Teneurin-2 and Latrophilin-3^34^. This mutation had no measurable effect on protein expression or stability, and it is a well conserved N-glycosylation site across Teneurin family members in different species. Taken together, these data make N1751 a strong candidate for targeted assays probing how glycosylation modulates protein–protein interactions.

Interestingly, the only glycan that clearly affected thermostability, with an approximate shift of the melting temperature of 2°C, is N892 (Fig. 3). This residue is located adjacent to the cysteine-rich domain, a region implicated in calcium-dependent compaction and dimerization^35^. Loss of this glycan may increase local flexibility in a manner similar to calcium depletion, potentially destabilizing long-range interactions within the ECD.

Together, our findings provide a domain-resolved view of how N-glycosylation contributes to the recovery, stability, and potential functional modulation of a large synaptic receptor. By systematically mutating individual N-glycosylation sites across the Teneurin-3 extracellular domain, we uncovered that the structurally intricate YD shell appears particularly dependent on N-glycosylation for efficient expression and secretion, whereas mutations in other regions, such as the membrane-proximal domains, have comparatively limited effects. This library additionally offers potential to assess the site-specific role of N-glycosylation in protein-protein interactions. In particular, N1751, located adjacent to the Latrophilin-binding interface, represents a potential candidate for targeted binding assays to test the effect of glycosylation on protein-protein interactions^34^.

The present work provides a controlled biochemical baseline of Teneurin-3 glycosylation in HEK293E cells. Because glycosylation is known to present cell-specific profiles, especially in the brain, extension of our findings to a neuronal context represents an essential next step. Indeed, N-glycosylation in the brain is unusual compared to other tissues: several studies have reported that oligomannose glycans represent the predominant form of N-glycosylation in the brain^36–39^. For complementary studies in neurons, we first recommend expressing and purifying the ECD of Teneurin-3 from neurons to analyze its glycosylation profile using mass spectrometry. Second, we suggest repeating the glycomutant library expression and stability tests in neurons. Finally, expression of full-length glycomutants in neurons would provide insights into the role of N-glycosylation on protein subcellular trafficking, for instance, whether instable glycomutants are retained in the ER or degraded. Since many other synaptic CAMS are also heavily glycosylated, this type of experimental research is essential to understand how N-glycosylation shapes molecular recognition, synapse formation and circuit wiring.

## Material and methods

### N-glycosylation site prediction

Prediction of glycosylation was done using NetNGlyc, available at https://services.healthtech.dtu.dk/services/NetNGlyc-1.0/

### Protein preparation for glycoproteomic analysis

Recombinant mouse Teneurin-3 extracellular domain (Ten3 ECD), purified as described by Gogou et al.^28^, was dialyzed prior to mass spectrometric analysis. Protein samples were denatured, reduced and alkylated before proteolytic digestion. To maximize sequence coverage and glycopeptide identification, separate digestions were performed using trypsin, chymotrypsin and α-lytic protease. Digested peptides were subsequently analyzed by liquid chromatography coupled to tandem mass spectrometry (LC-MS/MS).

### Shotgun proteomic analysis

Proteolytic digest (approx. 250 ng) were injected to a reverse-phase nano-liquid chromatography system using an Acclaim™ PepMap™ 100 C18 separation column online coupled to a Q Exactive Plus Orbitrap mass spectrometer (Thermo Fisher Scientific, Germany) operated in positive ion mode. Data were acquired using data-dependent acquisition (DDA, top 10), consisting of a full MS scan followed by MS/MS fragmentation of the most abundant precursor ions. Full MS scans were acquired over an m/z range of 500–1800 at a resolution of 70,000, with an AGC target of 1E6 and 75ms max injection time, and MS/MS spectra were acquired at a resolution of 17,500. The ten most abundant precursor ions were selected for fragmentation using stepped higher-energy collisional dissociation (HCD, stepped CE of 24,28,32), with a max AGC target of 5E5 and 75ms max injection time. Dynamic exclusion was set to 20 ms and peptides with unassigned charge state, 8 and greater were excluded from fragmentation.

### Mass spectrometric data processing

Raw LC-MS/MS data were analyzed using Byonic (Protein Metrics, version 3.3.9). Spectra were searched against a custom database containing the mouse Teneurin-3 extracellular domain sequence (Q9WTS6-1) together with automatically generated decoy entries by Byonic. N-glycopeptide searches were performed using the Byonic mammalian N-glycan database containing 309 glycan compositions. Searches were conducted with a precursor mass tolerance of 10 ppm and a fragment mass tolerance of 20 ppm. Carbamidomethylation of cysteine residues was specified as a fixed modification, while methionine oxidation was included as a variable modification. Up to three missed protease cleavages were allowed. To ensure high-confidence glycopeptide identification, all candidate N-glycopeptide spectra were also manually inspected. Assignments were accepted only when: (i) at least four peptide fragment ions supported the proposed sequence assignment, (ii) the majority of assigned ions corresponded to the dominant peaks in the spectrum, and (iii) the retention time was consistent with that of identical or closely related glycopeptides, and finally iv) characteristic oxonium ions (HexNAc) were present in the fragmentation spectra. Using these criteria, approximately 78% of the initially identified glycopeptide spectra were retained for downstream analysis. Glycosylation sites and glycan compositions were subsequently compiled across all protease digests to generate a site-specific N-glycosylation map of Teneurin 3. Glycopeptide identifications obtained by LC–MS/MS were filtered according to their Byonic identification scores. Identifications with a 2D posterior error probability (PEP 2D) ≤ 0.01 and a Byonic score ≥ 200 were retained for further analysis. Glycopeptides identified across the different protease digests were mapped to their corresponding N-glycosylation sites in the full-length Teneurin-3 sequence using manually curated residue positions. For each N-glycosylation site, identical glycan compositions detected multiple times were counted only once, and subsequent analyses were therefore performed on the set of unique glycan compositions identified at each site. For each unique glycan composition, the numbers of HexNAc, hexose (Hex), fucose (Fuc) and N-acetylneuraminic acid (NeuAc) residues were extracted. Glycans were additionally grouped into oligomannose, hybrid, and complex categories according to their monosaccharide composition.

### Vectors and cloning

The extracellular domain (ECD) of mouse Teneurin-3 was generated based on the sequence of Q9WTS6-2, corresponding to the A0B0 isoform. However, amino acid numbering of N-glycosylation sites, was based on Q9WTS6-1 (A1B1), which was used as the reference isoform throughout this study. The plasmid encoding the full mouse Teneurin-3 ECD was generated by amplifying the corresponding sequence from a Biocat template, followed by subcloning into the pUPE106.03 vector (ImmunoPrecise Antibodies) using the BamHI and NotI restriction sites, as previously described by Gogou et al.^28^. The vector contains an N-terminal cystatin secretion signal and an N-terminal 6xHis tag.

Glycomutants N1836, N1937, N2140, N2280 and N2592 were obtained by PCR-based mutagenesis and restriction ligation cloning. N892, N1211, N1543, N1560, N1656, N1693 and N1751 were obtained using PCR based mutagenesis and Gibson assembly. N380, N419, N670 and N869 were cloned using MOSAIC^40^.

### Cell culture

Epstein–Barr virus nuclear antigen I-expressing HEK293 cells (HEK-E; U-Protein Express) were cultured in FreeStyle293 expression medium with GlutaMAX (FreeStyle; Gibco) supplemented with 0.2% fetal bovine serum (FBS, Gibco) and 0.1% Geneticin (G418 Sulfate; Gibco). Cells were grown at 37°C and 5% CO2.

### Transfection

0,32×10^6^ cells/mL were plated in 5mL of FreeStyle293 expression medium with GlutaMAX (FreeStyle; Gibco) in 6-well plates. After 24h, 7.5 μg of PEI was mixed with 2.5 μg of DNA in 200 μL of Opti-MEM per condition. After 20 minutes incubation at room temperature, this mix was added on the cells. 500 μL of medium supplemented with 5,5% Primatone was added to the cells 6 hours after transfection. The cell medium was harvested 6 days after transfection, after centrifugating the cells at 300 xg for 10 min. The medium containing the bait protein was then kept at -20°C.

### Protein purification

Recombinant proteins were purified from HEK293-E cell culture supernatants collected 6 days after transfection. Conditioned medium (4 mL) was clarified by centrifugation and diluted with Buffer A (25 mM HEPES, 500 mM NaCl, pH 7.8) to a final volume of 10 mL. Ni Sepharose excel beads (Cytiva, Fisher Scientific, Catalog 1341518740; 400µL per sample) were pre-equilibrated in Buffer A and added to the diluted medium. Binding was carried out for 1h at 4 °C on a rotating wheel. Beads were then transferred to spin columns (Bio-Rad), washed three times with 250 µL Buffer A, and finally subjected to a dry spin to remove residual buffer. Bound proteins were eluted with 100 µL Buffer B (25 mM HEPES, 500 mM NaCl, 500 mM imidazole, pH 7.8) following a 10 min incubation at 4 °C. Where required, Buffer B was diluted 1:2 in Buffer A to reduce the imidazole concentration. The buffer was change using Zeba™ Spin Desalting Columns (Thermo Fisher Scientific, Catalog 89882) according to the manufacturer’s instructions for the following buffer: 20 mM HEPES, 150 mM NaCl, 2 mM CaCl2 (optional), pH 7.8.

### Thermostability assay

Thermostability assay was conducted on purified Teneurin-3 glycomutant solution, obtained at the previous step, at the concentration of 0.5 mg/mL. SYPRO Orange dye (Invitrogen) was diluted to 5× working concentration and filtered through a 0.22 µm membrane. Final assay mixtures contained 60 µg/mL protein, 1× dye, and buffer adjusted to a final volume of 25 µL. Thermal denaturation was monitored on a QuantStudio 3 Real-Time PCR system (Thermo Fisher Scientific) using a temperature ramp from 5 °C to 95 °C at 0.02 °C/s. Each condition was tested in triplicate. Melting temperatures (Tm) were determined as the x-axis intercept of the smoothed second derivative of the melting curve, between the valley and the subsequent peak observed in the raw data.

### SDS-PAGE and Western Blot Analysis

Samples were diluted 1.5-fold in sample buffer (30% w/v glycerol, 6% SDS, 0.03% bromophenol blue, 187.5 mM Tris, 0.06% β-mercaptoethanol) and boiled at 98°C for 10 min. SurePAGE™, Bis-Tris, 10×8, 4-12%, 15-well gels (GenScript) were loaded with 14 µL of the heated sample and electrophoresed at 200 V for 30 min. Gels were either stained using InstantBlue Coomassie Protein Stain (Abcam) and imaged with a Chemidoc imager (Bio-Rad), or transferred to a membrane using the Trans-Blot Turbo Transfer System (Bio-Rad) for western blotting. The membrane was blocked in 15 mL of 3% BSA (Carl Roth) prepared in TBS-T buffer (20 mM Tris, 150 mM NaCl, 0.1% Tween 20) for 1 h at room temperature. It was then incubated overnight at 4°C with primary antibodies (0.5 µL anti-6xHis tag, Thermo Fisher Scientific, diluted in 1 mL TBS-T buffer). Following three 10-min washes in 10–15 mL TBS-T buffer, the membrane was incubated with secondary antibodies (1:5000 HRP-conjugated anti-mouse diluted in 10 mL TBS-T buffer) for 1 h at room temperature. After another three 10-min washes in 10–15 mL TBS-T buffer, chemiluminescent detection was performed using a two-component luminol enhancer solution (Thermo Fisher Scientific) for 5 min, and the signal was captured with a Chemidoc imager (Bio-Rad).

### Glycoshield modelling

Glycan shielding was modelled on the cryo-EM structure of the mouse teneurin-3 A1B1 monomer (PDB 8R50) with GlycoSHIELD^29^. Each N-glycosylation sequon was assigned a representative glycan according to its glycoproteomic classification. The three oligomannose sites (N1656, N2280, N2592) received Man9. The ten complex/hybrid sites (N869, N892, N1211, N1543, N1560, N1693, N1751, N1836, N1937, N2140) received core-fucosylated, monogalactosylated biantennary FA2G1. For each site, all 30,001 conformers from the GlycoSHIELD library (derived from molecular dynamics) were grafted onto the Asn side chain in random order. Conformers that clashed sterically with the protein were rejected, using a Cα-based distance criterion with a 3.5 Å threshold. Glycan ensembles were superimposed on the protein Cα atoms and visualised in UCSF ChimeraX 1.9.

## Acknowledgments

We would like to thank Fiona Murphy, Deep Sandhu, and Amke Bernaerts for their contributions to this work. This publication is part of the project Nanoconscious citizens (with project number NWA.1418.24.001) of the research programme NWA L3 – Innovative projects within routes 2024, which is financed by the Dutch Research Council (NWO).

