## Supplemental figures for "A glycomutant library reveals site-specific contributions of N-glycans across the Teneurin-3 extracellular domain"

**Supporting information**

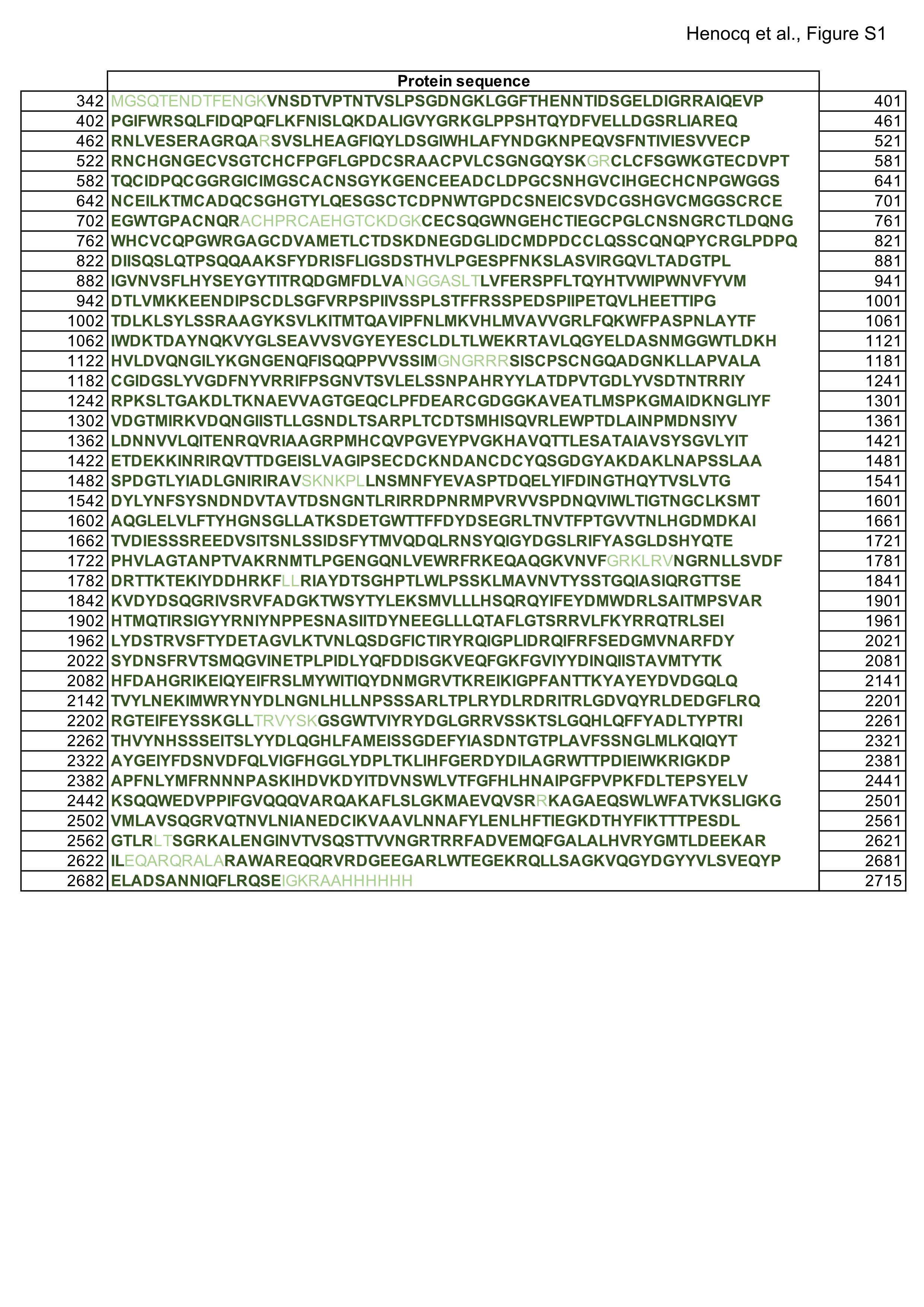

**Figure S1:** **Figure X. LC–MS/MS sequence coverage of the Teneurin-3 extracellular domain.** Protein sequence coverage was determined by combining peptide identifications from all LC–MS/MS datasets obtained after digestion with trypsin, α-lytic protease, and chymotrypsin. Residues detected by mass spectrometry are in bold, while residues not covered are in dim green.

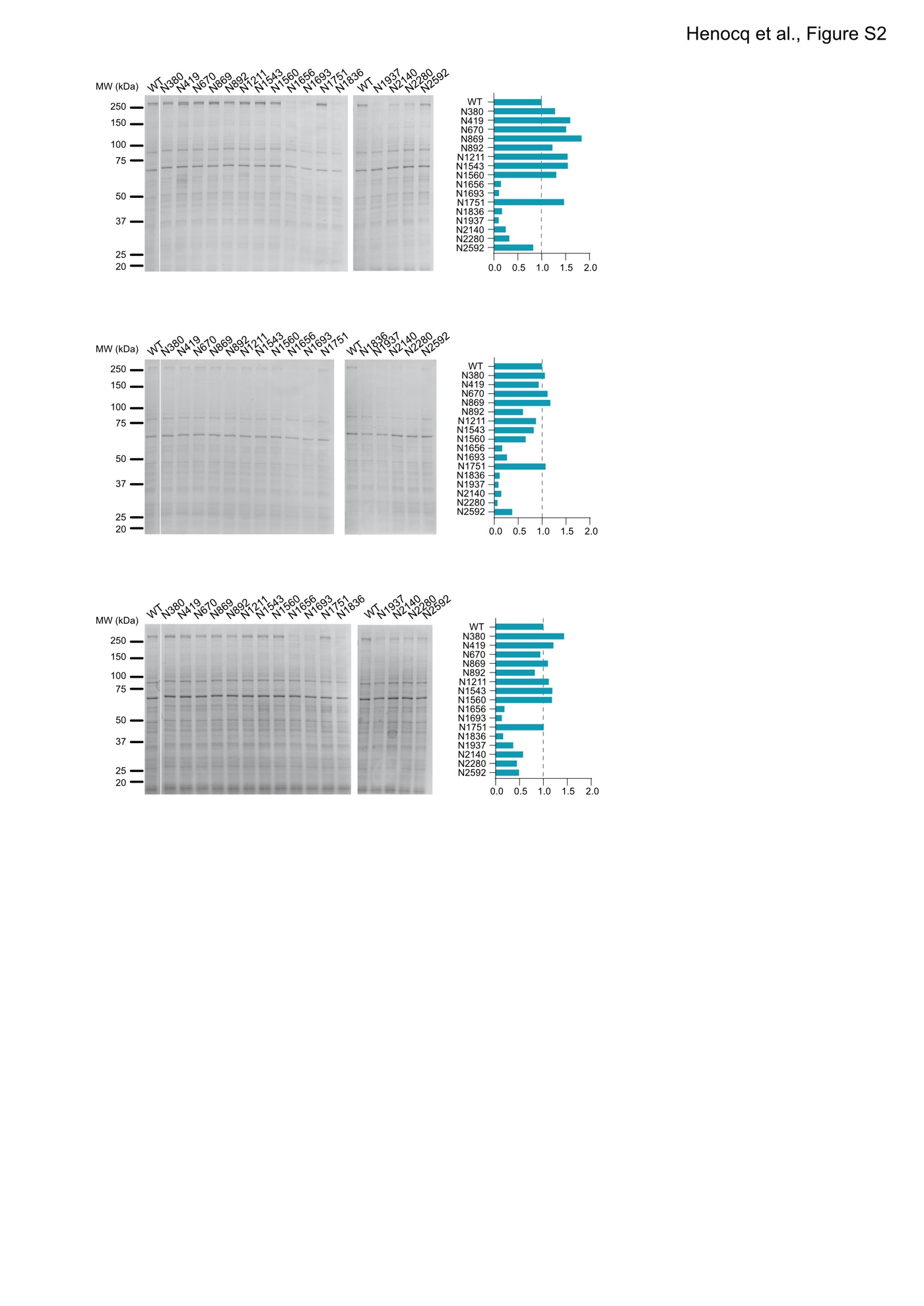

**Figure S2: Triplicate secretion of Ten3 ECD glycomutant library On Coomassie stained protein gel**

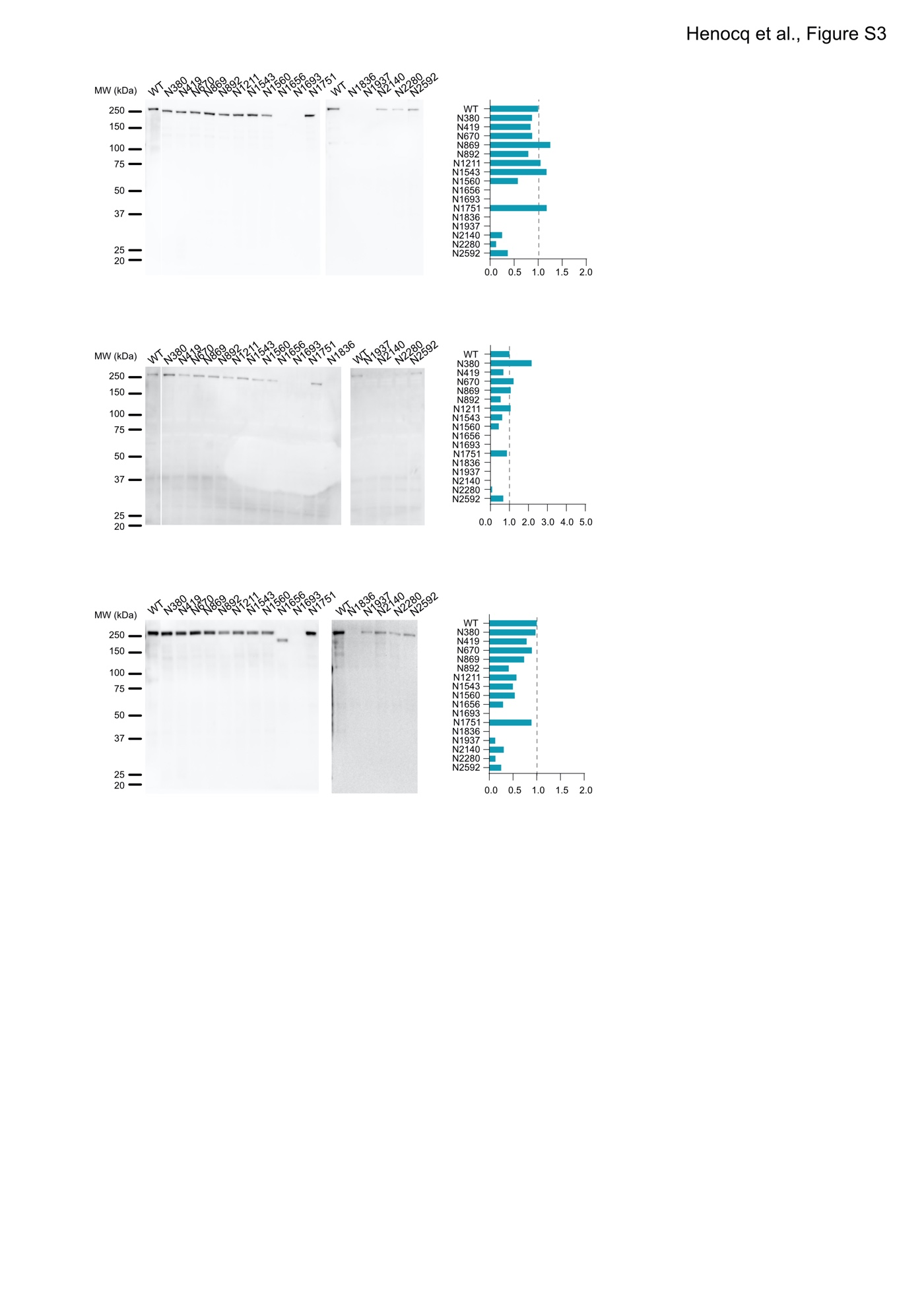

**Figure S3: Triplicate secretion of Ten3 ECD glycomutant library on Western blot revealed with anti-his antibody**

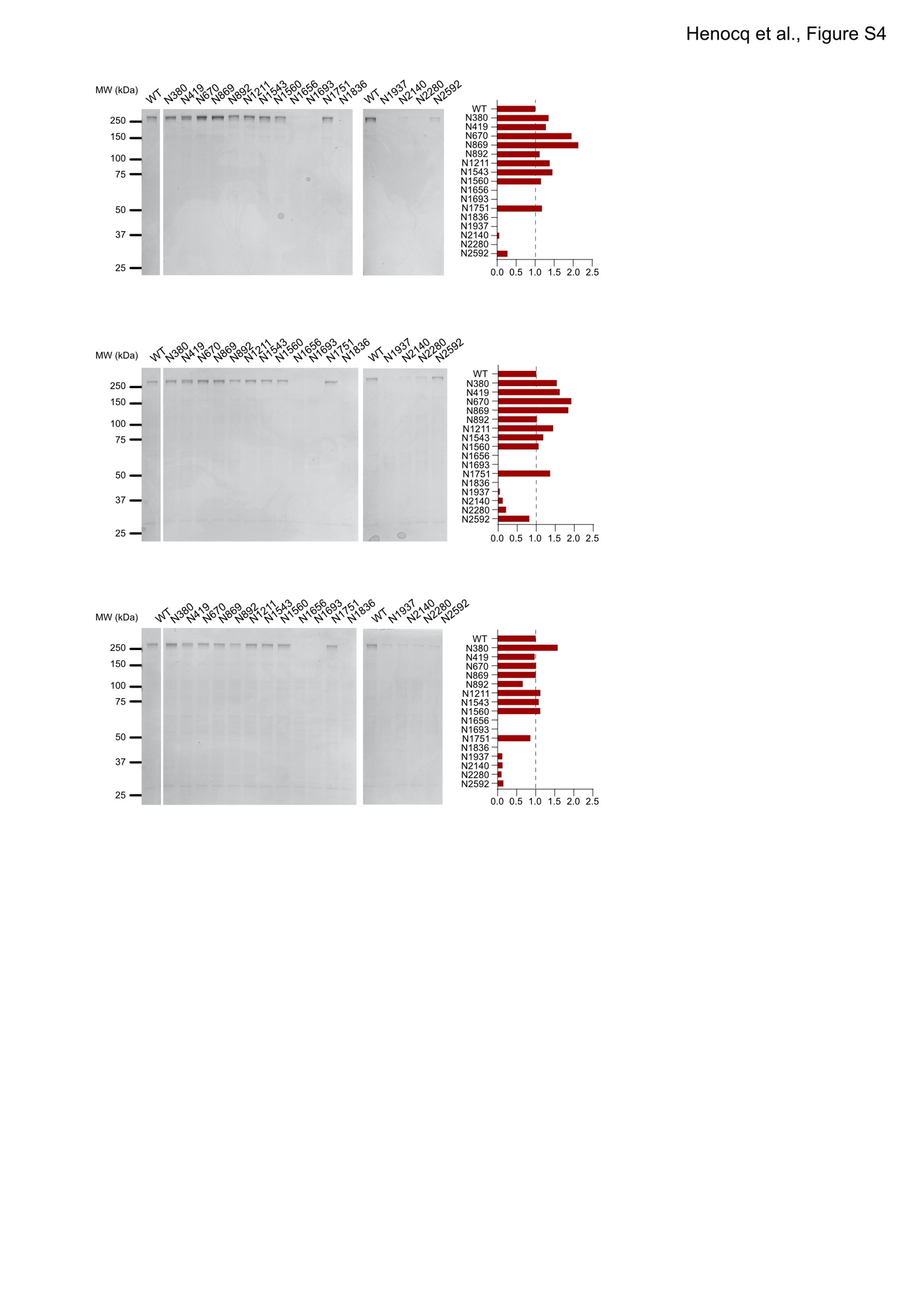

**Figure S4: Triplicate secretion of Ten3 ECD glycomutant library On Western blot revealed with anti-his antibody**

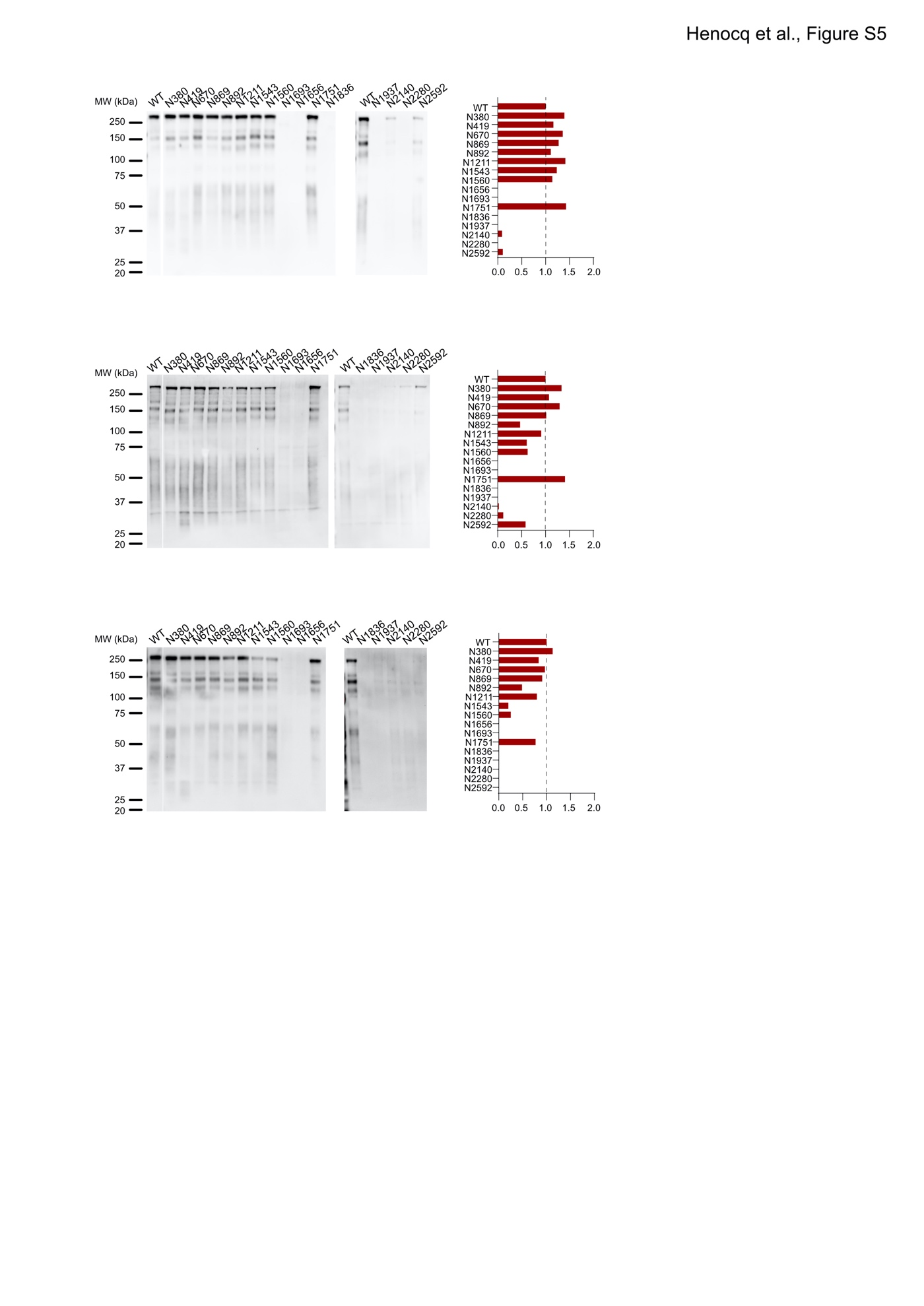

**Figure S5: Triplicate secretion of Ten3 ECD glycomutant library On Western blot revealed with anti-his antibody**

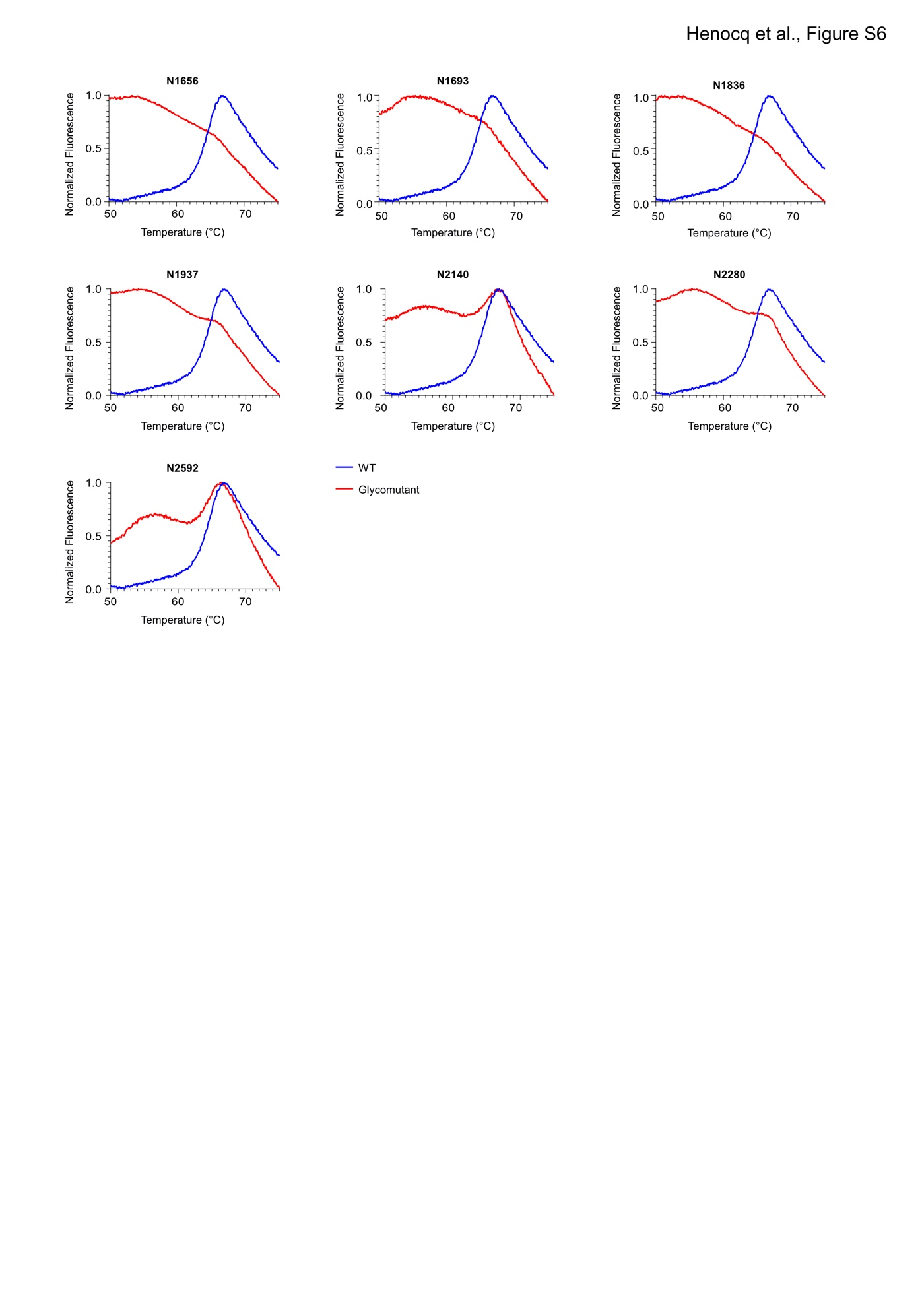

**Figure S6:** **Thermostability assay of the Teneurin-3 ECD glycomutants with compromised secretion compared to the wild-type.** Data within the 50–75°C range were normalized using the formula: (x − min(value)) / (max(value) − min(value)) where x represents the fluorescence value at a given temperature point, and min(value) and max(value) correspond to the minimum and maximum fluorescence values observed across the dataset within the specified temperature range.

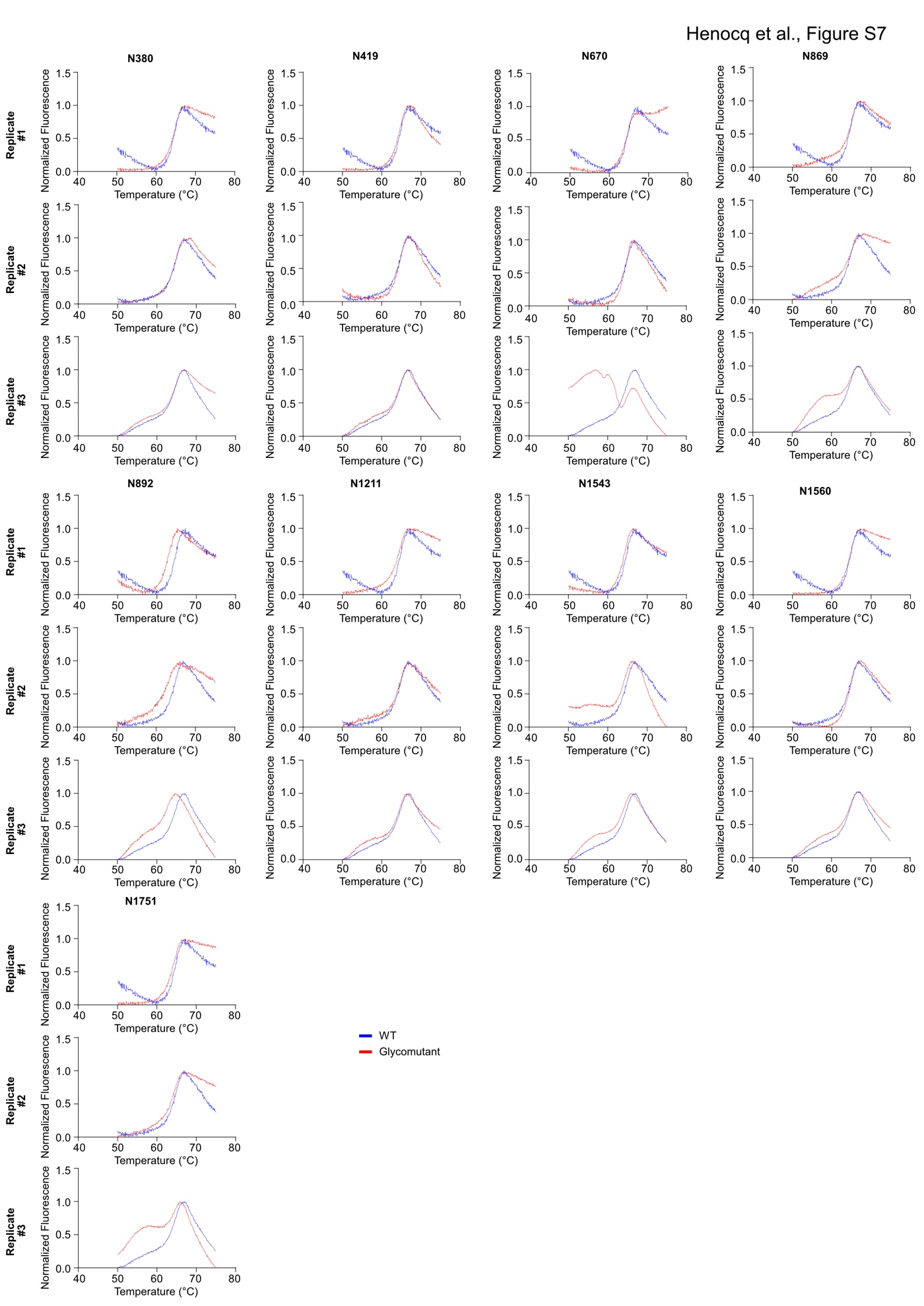

**Figure S7:** **Individual biological replicates of thermostability assay of expressed Teneurin-3 ECD glycomutants.** Data within the 50–75°C range were normalized using the formula: (x − min(value)) / (max(value) − min(value)) where x represents the fluorescence value at a given temperature point, and min(value) and max(value) correspond to the minimum and maximum fluorescence values observed across the dataset within the specified temperature range.
